# CD1a mediated Immune Responses to High Fat Diet Produces Sexually Divergent Metabolic Phenotypes

**DOI:** 10.64898/2026.12.13.773553

**Authors:** Julio Ayala Angulo, Kiara Wiggins, Miranda L. Lopez, Christy Nguyen, Zena Del Mundo, Naveena Ujagar, Christopher Garcia, Gabriela De Robles, Rosalyn Pham, Sacred Moseley, Hannah Choi, Rey Hoshi, Jonathan Ross, Johnathan Arriola, Carrie Jackson, Angie Rivera, Stefan Andrade, Nandini Naidu, Joshua Kim, Selma Masri, Cholsoon Jang, Marcus Seldin, Dequina Nicholas

**Affiliations:** Department of Molecular Biology and Biochemistry, University of California Irvine, Irvine, CA, United States/; Department of Biological Chemistry, University of California Irvine, Irvine, CA, United States; Center for Epigenetics and Metabolism, University of California Irvine, Irvine, CA, United States

**Keywords:** CD1a, Lipids, Glucose, Metabolism, Inflammation, Sex-Differences

## Abstract

Dietary excess alters lipid availability and adaptive immunity, yet the contribution of lipid antigen presentation to metabolic outcomes remains unclear. Here, we show that transgenic expression of human CD1a, a lipid antigen-presenting molecule absent from mice, produces sex-dependent responses to high fat feeding. Despite comparable diet-induced adiposity, male CD1a transgenic mice resist hyperinsulinemia and exhibit altered substrate utilization and hepatic lipid composition. Conversely, females develop hyperglycemia, impaired glucose tolerance, elevated luteinizing hormone and testosterone, disrupted estrous cycling, and cystic follicles. These divergent outcomes accompany distinct adipose immune responses. Males accumulate T cells despite suppressed immune effector transcriptional programs, whereas females exhibit B cell enrichment and increased immunoglobulin-associated programs. Adipose lipidomics further reveals sex-dependent lipid environments. Together, these findings identify CD1a as a determinant of sex-dependent immunometabolic responses to dietary excess and establish a model for investigating how lipid antigen presentation shapes adaptive immunity and metabolic physiology.

## Introduction

Dietary excess alters systemic and tissue lipid abundance and composition, with consequences for both metabolism and immune function. Lipid changes characteristic of obesity including elevated free fatty acids (FFA) and triglycerides (TGs) and increased visceral adipose tissue (VAT) contribute to the metabolic dysfunction characteristic of type 2 diabetes mellitus (T2DM)^1^, and previous work has shown that plasma FFA and glycerol maybe predictive of hyperglycemia and T2DM onset^2,3^. More recently appreciated, T2DM and obesity are also characterized by low-grade chronic inflammation both systemically and in adipose tissue^4–13^.

Extensive work has established that cellular metabolism regulates T cell function and differentiation^11,14,15^ with recent work highlighting rapid functional responses to systemic metabolic changes^16^ demonstrating how sensitive T cells can be to their nutrient environment. The relationship of metabolism to adaptive immune function is reciprocal. Both T and B cells can influence adipose biology and glucose homeostasis ^17–19^. However, despite the documented presence of T and B cells across several metabolic tissues and changes in their frequencies and functions under excess lipid exposure^9^, the recognition pathways connecting the lipid environments to adaptive immune responses remain incompletely understood. Defining how changes in lipid availability engage adaptive immunity may therefore reveal mechanisms linking dietary excess to metabolic outcomes.

CD1a molecules provide a direct route through which lipids engage adaptive immunity. CD1a is a lipid antigen presenting molecule expressed on human Langerhans cells as well as subsets of dendritic cells that activate T cells in response to self and foreign lipid antigens. CD1 reactive T cells are a normal component of the human αβ T cell repertoire, estimated to comprise 1–10% of circulating T cells ^20^. Recent work demonstrates the capacity of CD1a to mediate lipid-antigen specific responses as illustrated by Th17 cell memory formation and recall in response to the poison ivy lipid-irritant urushiol in both human and human CD1a transgenic mice (CD1a mice)^21^. These findings support the notion that CD1a dependent recognition is regulated by the bound lipid. Permissive ligands allow TCR access to the CD1a surface, whereas particular sphingomyelins inhibit TCR engagement^22^. Together, these properties make CD1a a plausible link between changes in lipid composition and availability and adaptive immune responses during high fat diet.

Animal models are essential for defining the physiological consequences of lipid antigen presentation. However, mice lack CD1a, making standard mouse models of diet-induced obesity insufficient to capturing the contribution of CD1a to lipid-induced adaptive immune responses. Consequently, the role of CD1a in immune and metabolic adaptation during high fat feeding remains unresolved. Further, sex may influence the consequences of CD1a expression through differences in lipid metabolism and immune regulation^23–25^. In humans, males and females differ in fat distribution, lipid composition, and the enzymatic pathways that generate and remodel lipid species, potentially creating distinct pools of ligands available for CD1a presentation^23,26–29^. Sex-dependent susceptibility is also evident in mice, with female C57BL/6 mice generally showing greater resistance to HFD-induced metabolic dysfunction than males^17^. Together, these observations raise the possibility that CD1a operates within distinct lipid and immune environments in males and females. Whether CD1a expression modifies their divergent responses to dietary excess remains unknown.

Here we demonstrate that expression of human CD1a in mice produces sexually divergent responses to HFD. Male CD1a mice do not display HFD-associated hyperinsulinemia as is observed in WT mice. These improved metabolic outcomes are supported by increased lipolysis and liver fatty acid oxidation. Conversely, female CD1a mice are sensitized to the negative effects of HFD. They develop poor glucose regulation concurrent with reproductive symptoms consistent with polyendocrine metabolic ovary syndrome (PMOS). These sexually divergent metabolic outcomes are accompanied by distinct adipose immune responses.

## Materials and Methods

### Mice

C57BLl/J mice were used as for Wild type control mice. hCD1a-expressing (CD1a) mice were produced by the Sugita lab, and kindly shared by the Winau lab at Harvard^30^. CD1a mice were backcrossed onto the C57BL/6J genetic background before being intercrossed to generate homozygous offspring. All mice were housed in a pathogen-free facility with a standard 12hr light/dark cycle. All mice received food and water ad libitum. All mice were on standard mouse chow until start of a 45% High Fat Diet (HFD)(D12451, Research Diets) and 10% Low Fat Diet (LFD) (D12450H, Research Diets) at 10 weeks of age. Mice were on diets 16 weeks (Intermediate), and 35 weeks (Long). Food consumption was determined by the difference of the mass of the food given per cage and food left over after a week divided by the number of mice in each cage. All animal studies were carried out under supervision and with approval of Institutional Animal Care and Use Committee at the University of California, Irvine.

### Analysis of human genetic and transcriptomic datasets

CD1A gene–trait evidence was retrieved from the AMP Common Metabolic Diseases Knowledge Portal through the HuGeAMP BioIndex API^31^. Phenotype-level Human Genetic Evidence (HuGE) scores and common- and rare-variant Bayes factor records were queried to identify traits with genetic evidence implicating CD1A. Published gene-level HuGE scores were summarized across phenotypes.

Sex-dependent CD1A expression was assessed using GTEx v8 RNASeQC sample-level transcripts per million (TPM) values for ENSG00000158477.6^32^. Expression distributions were compared between female and male donors within each of 44 tissues using a two-sided empirical Mann–Whitney rank-sum test with 20,000 permutations of sex labels within each tissue. Expression was summarized as the median and interquartile range. No cross-tissue multiple-testing correction was applied; p < 0.05 was considered nominally significant.

Sex-stratified regional associations were examined using Neale Lab UK Biobank imputed-v3 genome-wide association study (GWAS) summary statistics from female and male participants of European ancestry. Variants within the CD1A ±500-kb interval (GRCh37 chr1:157,724,214–158,728,059) were evaluated for HbA1c. For variants matched between female and male datasets, differences in effect estimates were evaluated using Z = (βfemale − βmale)/√(SEfemale² + SEmale²), where β and SE denote the reported effect estimate and its standard error, respectively. To integrate sex-dependent HbA1c associations with evidence of CD1A regulation, 16 variants from HuGeAMP HbA1c credible set 9 were evaluated using their fine-mapping posterior probabilities and sex-stratified UK Biobank effect estimates and standard errors. Direct sex-difference statistics were calculated as described above. Variants were annotated using GTEx v8 targeted CD1A expression quantitative trait locus (eQTL) results from spleen, subcutaneous adipose tissue, whole blood, and terminal ileum, together with ENCODE candidate cis-regulatory element annotations obtained through the UCSC Genome Browser. Fine-mapping probabilities, sex-specific HbA1c effects, sex-difference p values, and CD1A eQTL evidence were integrated for visualization. Sex-difference p values were evaluated against a locus-wide significance threshold of approximately 1.3 × 10⁻. Regulatory annotations were used to assess supporting evidence rather than to establish colocalization or causality.

### Targeted Locus Amplification (TLA) and Analysis

Male mouse splenocytes were isolated. Mononuclear cell DNA was then processed as published by Hottentot et al. 2017^33^. Briefly, cells are fixed in paraformaldehyde before lysis. Lysates were restriction enzyme digested with NlaIII overnight at 37C. After deactivation, DNA was ligated with T4 ligase for minimum 2hr at room temperature and then digested with proteinase K. DNA was then purified by phenol-chloroform extraction and ethanol precipitation. Dry pellet was reconstituted and digested once more with NspI overnight at 37C. DNA was ligated once more overnight at 16C. DNA was precipitated with ethanol and further cleaned with CleanNGS (CNGS005, Bulldog Bio). DNA concentrations and quality were verified by Nanodrop. 200ng DNA was amplified using human CD1a primers in 4 separate reactions. PCR product was cleaned with CleanNGS beads prior to isolation with ethanol. Product was resuspended in MilliQ water and quality checked by Nanodrop. Amplicons were sent for Nanopore sequencing to Plasmidsaur (Watterson Park, KY). FASTQ files were run through NanoPlot^34^ and Chopper to filter low quality reads before alignment with minimap2^35^ to a hybrid reference of the mouse genome (GRCm39) and human CD1a gene (ENSG00000158477). Structural Variants (SV) were called with SVIM to search to determine Tandem Repeats with splitters/soft clipping regions as potential insertion site. All SVs and aligned sequences were visualized with IGV^36^.

### Body weight and body composition

Body weights were measured at the beginning of each week, and body composition measurements were taken using the EchoMRI™ Whole Body Composition Analyzer on the 24th week of treatment.

### Glucose Measurements

Prior to performing a glucose tolerance test mice were fasted for 4hr with free access to water and weighed for calculation of glucose i.p. injection (Formula: Volume of glucose for injection (μL) = 7.5*body weight (g)). Glucose was prepared as a 20% stock solution. Blood glucose was measured prior to injection and at 15-, 30-, 60-, and 90-minutes post injection. Blood was obtained from a tail tip bleed, and blood glucose levels were measured using Counter Next glucose strips on a handheld Counter Next One glucometer. Glucose area under the curve (AUC) was calculated relative to each animal’s baseline glucose value measured immediately prior to glucose administration.

### Insulin Tolerance Test (ITT)

Prior to ITT, mice were fasted for 4hr with free access to water. Mice were weighed just prior to I.P. injection with 2U/kg of insulin. Blood sugar was measured prior to injection and at 15, 30, 60, 90, and 120 minutes. Mice were monitored between time points for activity and other signs of hypoglycemic shock. Glucose was injected subcutaneously to rescue mice if mice became lethargic and/or temperature dropped. Rescued mice were removed from ITT analysis.

### Tissue Collection

Prior to tissue collection mice were fasted for 4hrs with free access to water. Female mice were cycled and verified to be in diestrus before euthanasia. Mice were euthanized and whole blood was collected via cardiac puncture. Samples for histology were isolated and immediately place in 10% buffered formalin in coplin jars(#75810-268, Leica Biosystems) at 4C for 48 hours before being placed into 70% ethanol. Tissues were then submitted to the University of California, Irvine Experimental Tissue Resource Core for processing and staining. Tissues were stained with hematoxylin and eosin. Sections were imaged using a Hamatsu Nanozoomer slide scanner at 20X and stitched by NDPIview.

Liver, adipose, and quadriceps femoris tissues were quickly dissected and snap-frozen in liquid nitrogen with a pre-cooled Wollenberger clamp. Frozen tissue samples were ground at liquid nitrogen temperature with a CryoMill (Retsch). Pulverized tissues were used for bulk RNA sequencing or lipidomics analysis.

Tissues for flow cytometry were placed into complete RPMI with 10% FBS on ice until processing into a single cell suspension.

### Blood Collection

Blood collection was performed either by lateral tail vein bleed (16 week cohorts) or retro-orbital bleed (35 week) under Isoflurane anesthesia. Both blood from date of euthanasia and longitudinal bleeds were collected from cardiac puncture in heparin coated tubes. Blood was collected into heparin coated tubes to prevent clotting and centrifuged at 16,000g for 15 minutes to separate plasma. Small of amount of male whole blood was flash frozen and set aside for A1c assay. Where specified, blood was allowed to clot before centrifuged as above and serum collected.

### Mouse Bulk RNA Sequencing Lipid measurements using LC–MS

For lipid extraction, samples were mixed with −20 °C isopropanol (20 µl per mg tissue), vortexed and immediately centrifuged at 15,800g for 20 min at 4 °C. The supernatant (70 µl) was loaded into glass LC–MS vials. Lipids were analyzed by a quadrupole–orbitrap mass spectrometer (Q-Exactive Plus Hybrid Quadrupole–Orbitrap) coupled to reverse-phase chromatography with electrospray ionization. LC separation was on an Atlantis T3 Column (2.1 mm × 150 mm, 3 µm particle size, 100 Å pore size; Waters) at 45 °C using a gradient of solvent A (1 mM ammonium acetate, 35 mM acetic acid in 90:10 water:methanol) and solvent B (1 mM ammonium acetate, 35 mM acetic acid in 98:2 isopropanol:methanol). The flow rate was 150 µl min^−1^. The LC gradient was: 0 min, 25% B; 2 min, 25% B; 5.5 min, 65% B; 12.5 min, 100% B; 16.5 min, 100% B; 17 min, 25% B; and 30 min, 25% B. Autosampler temperature was set at 4°C and the injection volume of the sample was 3 μL. MS analysis was acquired in positive ion mode with Full MS scan mode from m/z 290 to 1,200 and 140,000 resolution with the following operational parameters: AGC target, 3 × 10^6^; maximum IT, 500 ms; sheath gas flow rate, 40; aux gas flow rate, 10; sweep gas flow rate, 2; spray voltage, +3.8 kV and −3.5 kV; spray current, 33 μA; capillary temperature, 300 °C; s-lens RF level, 50; aux gas heater temperature, 360 °C. Data were analyzed using MAVEN software and Compound Discoverer software (Thermo Fisher Scientific).

### A1c

Mouse HbA1c assay kit (80310, Crystal Chem) was used to measure HbA1c from cardiac puncture blood according to manufacturer instructions.

### Hormone Immunoassays

LH and FSH levels were assessed with the MILLIPLEX MAP Mouse Pituitary Magnetic Bead Panel (Millipore Sigma, MPTMAG-49K). Serum Insulin, Glucagon, C-peptide 2, GIP, GLP-1, Resistin, and Secretin with the Mouse Metabolic Hormone Expanded Panel (Millipore Sigma, MMHE-44K). All assays were performed according to the manufacturer’s instructions. Reproductive hormone data analysis was restricted to serum from female mice in confirmed diestrus.

### Estrous Cycle Assessment

The estrous cyclicity was monitored for 9 days prior to euthanasia, approximately 4 weeks after LET or Placebo pellet implantation. Three independent reviewers conducted the assessments, with two reviewers blinded to both the treatment and the genotype of the mice. The stages were classified as follows: Proestrus, characterized by the presence of nucleated epithelial cells; Estrus, by the presence of cornified epithelial cells; Metestrus, by a mixture of cornified epithelial cells, nucleated epithelial cells, and leukocytes; and Diestrus, predominantly by the presence of leukocytes.

### Ovarian Histology

Fixed ovaries were trimmed, paraffin embedded, and serial sectioned at 10μm and then stained with hematoxylin and eosin by University of California, Irvine, Experimental Tissue Resource Core. Slides were scanned on a Hamamatsu Nanozoomer scanner. Corpora lutea and Follicular cysts were quantified from the average counts across four serial sections of each ovary from each mouse. Counts were made by an investigator blind to the treatment group. Histological analysis focused on corpus luteum and cystic follicles as primary indicators of ovulatory dysfunction and follicular arrest.

### Single Cell Suspension for Flow Cytometry

Adipose Isolation protocol was based from protocol from Li lab^37^. Mouse eWAT was finely minced before being incubated with 0.25% Collagen IV in RPMI with 2% FBS for 20 min. in 37C water bath with agitation. Adipose was then further homogenized up by repeated pipetting with 10ml serological pipet. Adipose homogenate was strained through 100 μm cell strainer and rinsed. Homogenate was centrifuged 450g for 10 minutes and the adipocyte layer removed. Cell pellet was resuspended in 1X RBC lysis Buffer (cat# 420302, Biolegend) for 5 minutes at room temperature and quenched with complete RPMI. Single cell suspension was passed through a 40 μm cell strainer before 4hr incubation at 37C with 1X Activation Cocktail with brefeldin A in complete RPMI (423304, Biolegend) before flow cytometry staining.

Thymus, spleen, lymph nodes, intestines and pancreas were mechanically disassociated with a pestle and 40 μm cell strainer on ice. Homogenates were centrifuged at 500g for 5 min before resuspending in 1X RBC lysis buffer, quenched, and resuspended in media before proceeding for flow cytometry staining.

### Spectral Flow Cytometry Staining

Adipose and liver samples were moved to V-bottom 96 well plates washed with chilled PBS before staining with 1:3200 Zombie NIR Viability dye (423106, Biolegend) in cold PBS for 20 minutes at 4C. Samples were quenched with FACS buffer (0.1% BSA in PBS with 2mM EDTA). Cells were then incubated in TruStain FcX 1:400 (101320, Biolegend) for 20 min at 4C. Cells were fixed and permeabilized with FoxP3 Transcription Factor staining kit (00-5523-00, ThermoFisher Scientific) according to manufacturer instructions. Surface and intracellular markers were stained overnight in permeabilization solution at 4C. Samples were washed X2 with permeabilization buffer before being resuspended in 1% PFA in PBS and ran through Cytek 3L Northern Lights Spectral Cytometer.

Tissues for CD1a expression survey were stained with Zombie NIR Viability dye and blocked with Fc block as above. Samples were stained with surface markers and anti-human CD1a for 20 minutes at 4C in the dark before being washed with FACS buffer and fixed with Cytofix (554655, BD) for 20 minutes at RT.

### Statistical Analysis

All data were presented as mean ± SEM for each group. Group differences for all datasets were analyzed using Two-Way ANOVA and post-hoc Tukey. Analysis and Graphs were done with GraphPad Prism 10. All statistical analyses with p ≤ 0.05 were considered statistically significant. For post hoc multiple comparisons, a connecting letter display was used, with groups not sharing a common letter considered significantly different (p ≤ 0.05).

## Results

### Male CD1a Tg mice are insulin sensitive on a high fat diet while female CD1a Tg mice are sensitized to HFD

We first aimed to determine whether CD1a had any association with human disease or traits using the Human Genetic Evidence (HuGE) scores AMP database from the Common Metabolic Disease Portal (CMDKO) for CD1A^31,38^. CD1a had a moderate score for involvement in the HbA1C phenotype, suggesting a potential link of CD1a to glycemic regulation (**Supp Fig. 1A).** Next, we assessed CD1a tissue expression stratified by sex using GenoType-Tissue Expression project (GTEX)^32^ data. In addition to the expected high expression of CD1a in skin, mucosa, and immune cells, we observed high CD1a expression in subcutaneous adipose tissue. Further, male and female significantly differ in CD1a expression in subcutaneous adipose (**Suppl Fig. 1B**). We then compiled the GTEX, eQTLS, and ENCODE cCRE data with UK Biobank sex effects to determine if alternate variants in CD1a locus correlated to changes in HbA1c and varied between sexes. One variant had a significant difference in HbA1C peak percentage between sexes (**Supplementary Figure 1C)**. Together, these data implicate sex-specific influence by CD1a on human Hb1Ac levels and therefore glycemic regulation.

**Figure 1.**
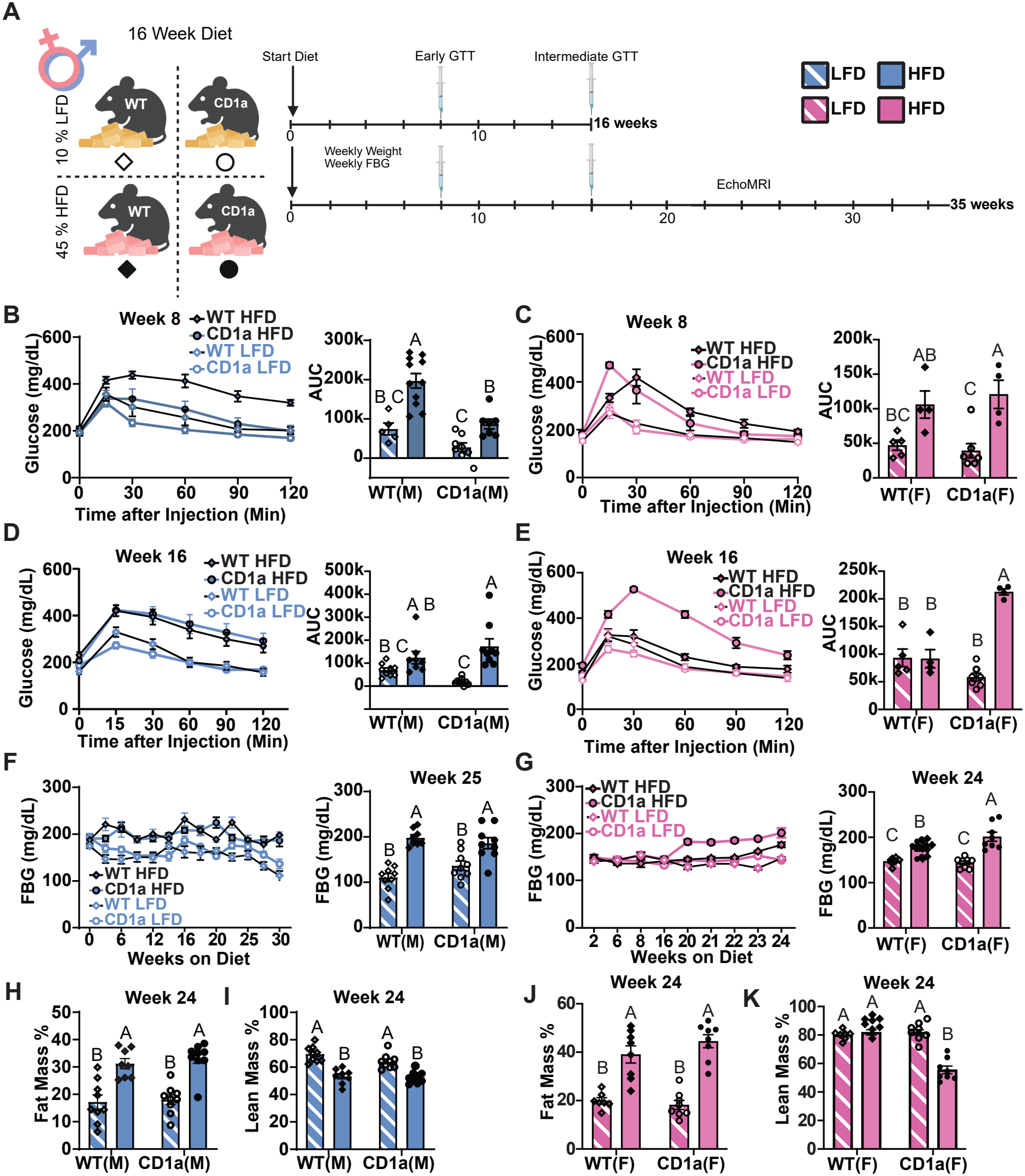
CD1a mice display sex-dependent glycemic response to HFD. **(A)** Diagram outlining experimental design of intermediate length (16 week, male n=7-11 female n=4-6) and long term length (35 week, male n=8-9, female n=7-8) of mice on 10% LFD and 45% HFD. **(B-C)** Mice were fasted for 4 hours prior to glucose measurements or Glucose Tolerance Tests (GTT). **(B)** male (blue) mice and **(C)** female (pink) mice IP Glucose Tolerance Test (GTT) at week 8 and AUC from individual curves, both represented as (Mean, ± SEM). **(D)** Male (blue) mice and **(E)** Female (pink) mice IP Glucose Tolerance Test (GTT) at week 16 and AUC from individual curves, both represented as (Mean, ± SEM) **(F-G)** Longitudinal fasting blood glucose (FBG, mg/dL) with comparison at last timepoint measured (Week 25 Male, Week 24 Female) show comparable FBG in male CD1a vs WT and hyperglycemia in female CD1a HFD vs WT HFD. **(H-I)** Male and **(J-K)** female body composition (Fat and Lean mass %, Mean ± SEM) from echoMRI. Different letters denote significant differences (p<0.05, two-way ANOVA with post-hoc Tukey).

To directly test the effects of CD1a on glycemic control, we used a transgenic human CD1a-expressing (hCD1aTg) mouse^30^. We first characterized the CD1A insertion site via Targeted Locus Amplification (TLA) to rule out unintentional gene disruptions. TLA, subsequent sequencing, and structural variant (SV) calling identified a single potential insertion site in a non-coding region on chromosome 6 between Rimklb and Mfap5 genes (**Supp Fig. 2A-C).** Tissue expression of CD1a in hCD1aTg mice showed expression consistent with patterns of expression in humans^31^, namely thymus and skin (**Supp Fig. 2D**). As expected, CD1a was primarily expressed in peripheral antigen presenting cells or thymic double negative T cells **(Supp Fig. 2E)**. CD1a expression is present in antigen presenting cells, particularly dendritic cells within adipose (**Supp Fig. 2F).** Overall, hCD1aTg mice generally recapitulate human CD1a expression described in healthy humans and can serve as a model for CD1a-mediated immune responses.

**Figure 2.**
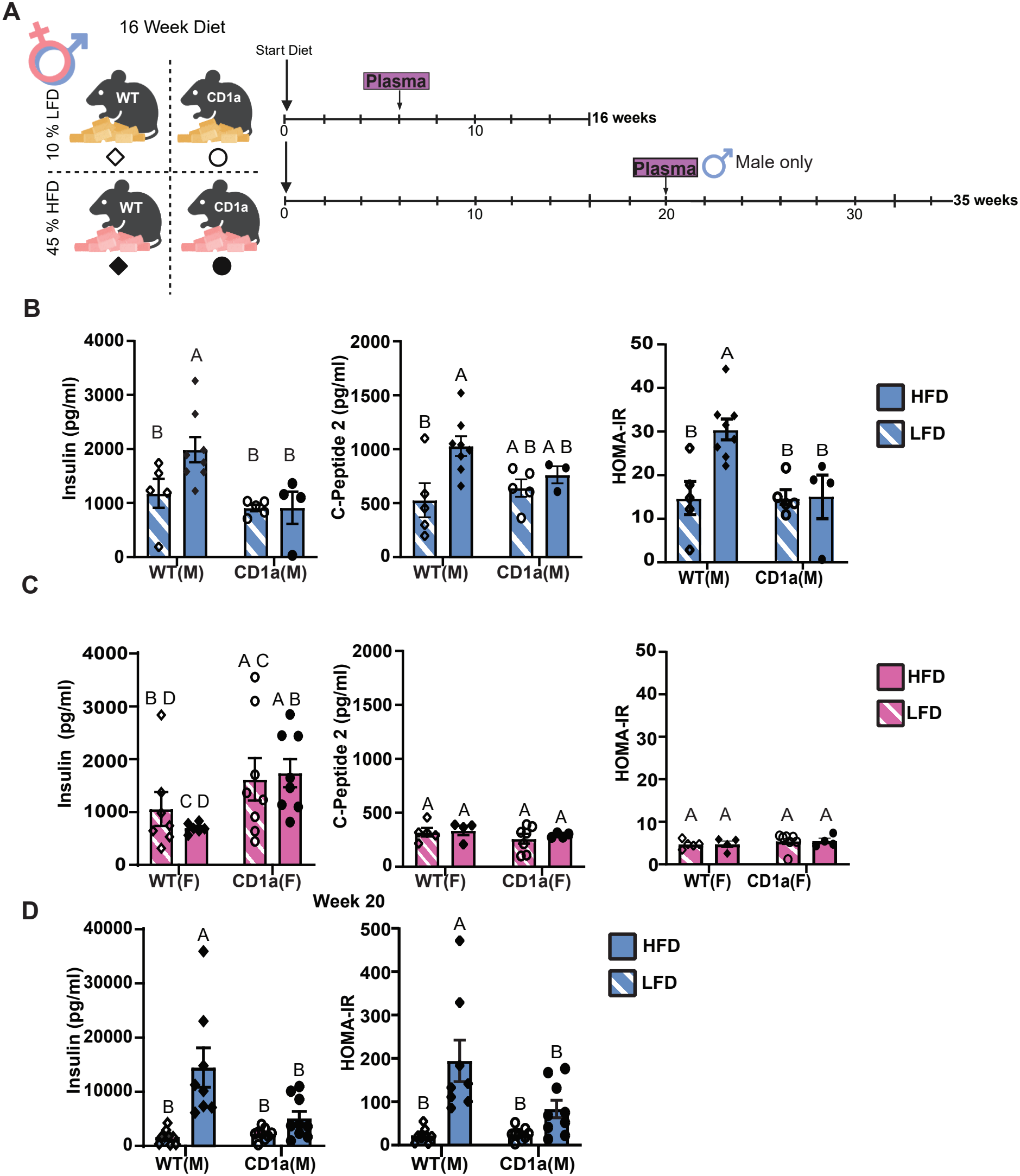
Only Male CD1a mice display lower Insulin Resistance at early and long term. **(A)** Schematic outlining early and long-term diet plasma collection for insulin metabolism. All mice were fasted 4hrs prior to tail vein bleeding for week 6 time point and retroorbital bleeding for long term week 20 time point. Long-term time point was measured for males only. **(B-C)** Fasting Insulin (pg/ml), C-Peptide 2 (pg/ml), and HOMA-IR scores (Mean ± SEM) of **(B)** male **(C) f**emale mice at early time point (Week 6). **(D)** Male fasting Insulin and HOMA-IR scores from fasted retroorbital bleeds at a long-term diet time point (Week 20) (Mean ± SEM). Different letters denote significant differences (p<0.05, two-way ANOVA with post-hoc Tukey).

To determine the influence of CD1a on glycemic control, we placed C57BL6/J (WT) and hCD1aTg (CD1a) of both sexes on 45% High Fat Diet (HFD) or a 10% Low Fat Diet (LFD) for an intermediate (∼16 weeks) or a long (∼35 weeks) term **(Fig. 1A)**. Both male and female WT mice gained weight comparably to matched CD1a mice throughout both the intermediate and long time frames **(Supp Fig. 3)**. We aimed to determine if glucose levels were disrupted independent of weight gain given the relationship of CD1a to HbA1c in humans. To this end, we performed glucose tolerance tests (GTTs) at early (∼8 weeks) and intermediate (∼16 week) time points and tracked fasting blood glucose out to ∼25 weeks (**Fig. 1B-G**). Male mice, irrespective of geneotype, showed a phenotype consistent with glucose intolerance across time points (**Fig. 1B,D, and F**). In contrast, female mice displayed genotype specific outcomes in glycemic regulation. At an early time point female CD1a mice on a HFD had a significant increase in glucose intolerance compared to female CD1a LFD controls **(Figure 1C).** This phenotype was maintained at an intermediate time point **(Figure 1E).** Longitudinal fasting blood glucose measurements confirmed that female CD1a had a sustained phenotype of elevated blood glucose (**Fig. 1G**). To determine if body composition changed commensurate to glucose regulation, we measured body composition by whole-body EchoMRI scan. Both male CD1a and WT mice showed comparable changes in fat mass and lean mass percentage **(Figure 1H-I)**. Female CD1a and WT also had comparable increases in fat mass percentages. However, where WT female mice preserved lean mass on HFD relative to LFD, CD1a HFD females had reduced lean mass compared to LFD controls **(Figure 1J-K)**. These data demonstrate a female-specific sensitization to HFD-induced hyperglycemia and glucose dysregulation by CD1a.

**Figure 3.**
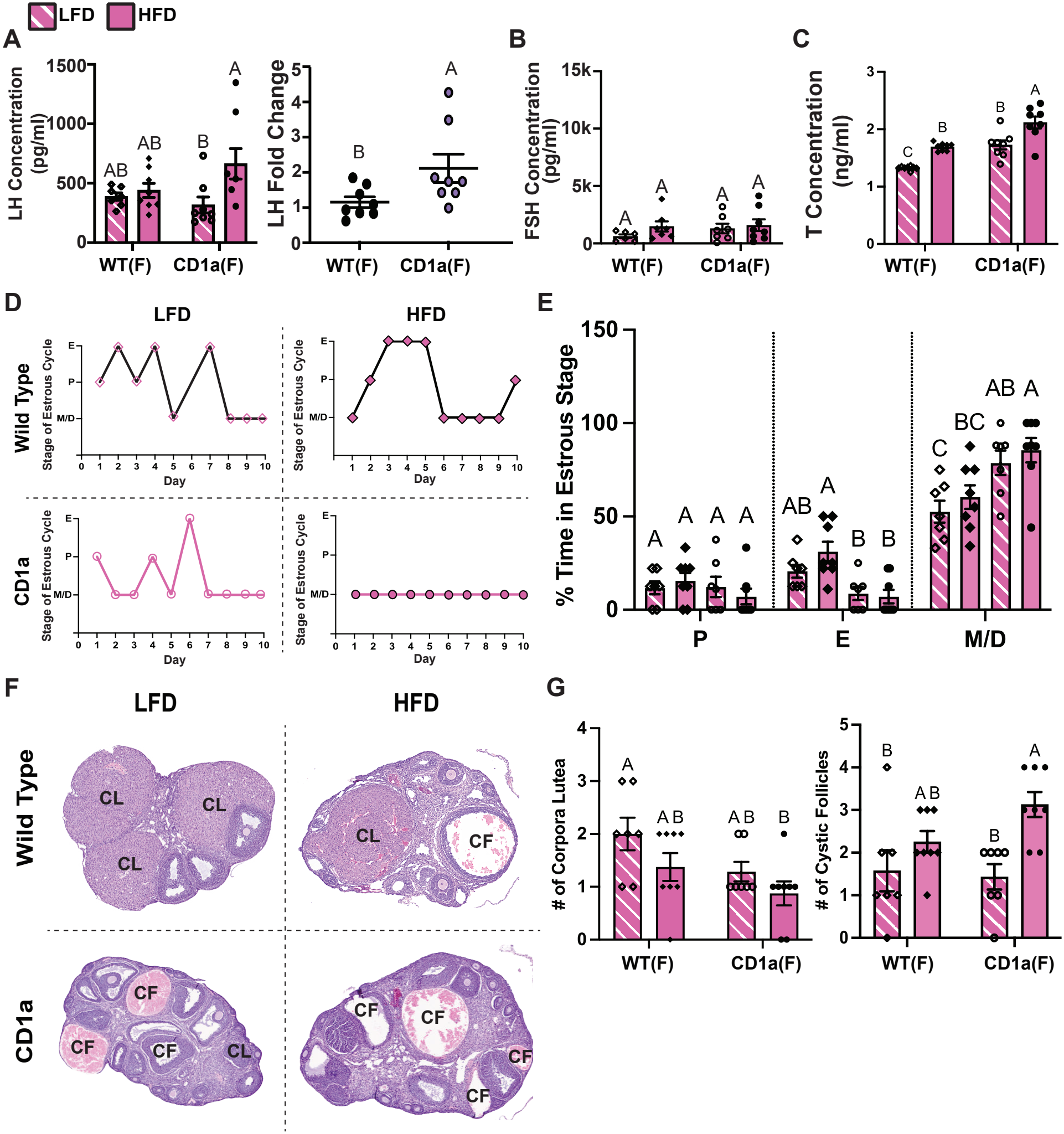
CD1a and HFD mice develop fulminate-PMOS-like symptoms. **(A)** Serum LH levels (pg/ml) and fold LH change of HFD normalized to LFD average for each genotype after 24 weeks on diet (Mean ± SEM). All female mice were cycled and retro-orbitally bled during diestrus. **(B)** Serum FSH concentration (pg/ml) after 24 weeks on diets (Mean ± SEM). Mice were retro-orbitally bled in diestrus. **(C)** Serum Testosterone concentration (ng/ml) (Mean ± SEM). **(D)** Representative estrus stage cycling and **(E)** quantification of percent of time spent in each stage 24 weeks on diet (Mean ± SEM). **(F)** Representative H&E ovary histology denoting Corpora Lutea (CL) and Cystic Follicles (CF) of long term (35 week on diet) mice **(G)** Quantification of number of CL and CF in ovary histology at week 16 after diet. Different letters denote significant differences (p<0.05, two-way ANOVA with post-hoc Tukey).

Glucose clearance is dependent on insulin secretion and sensitivity. Therefore, we sought to assess insulin and metabolic hormones that could impact glucose handling. We first performed weekly longitudinal measures of fasting hormones for 16 weeks to determine an appropriate time point for comparisons **(Supp Fig. 4A-Q)**. With the exception of insulin, GIP and leptin, no differences were observed in fasting hormone levels. Specifically, only male WT mice on HFD developed a consistent increase in fasting insulin, but CD1a HFD mice did not. A similar pattern was observed in C-Peptide 2 and GIP. **(Supp Fig. 4B-C and K)**. No changes in insulin or C-peptide 2 were noticeable in female mice **(Supp Fig. 4D-E).** Both male and female CD1a mice on HFD maintained lower leptin levels despite having similar average food consumption **(Supp Figure 4O-S)**.

**Figure 4.**
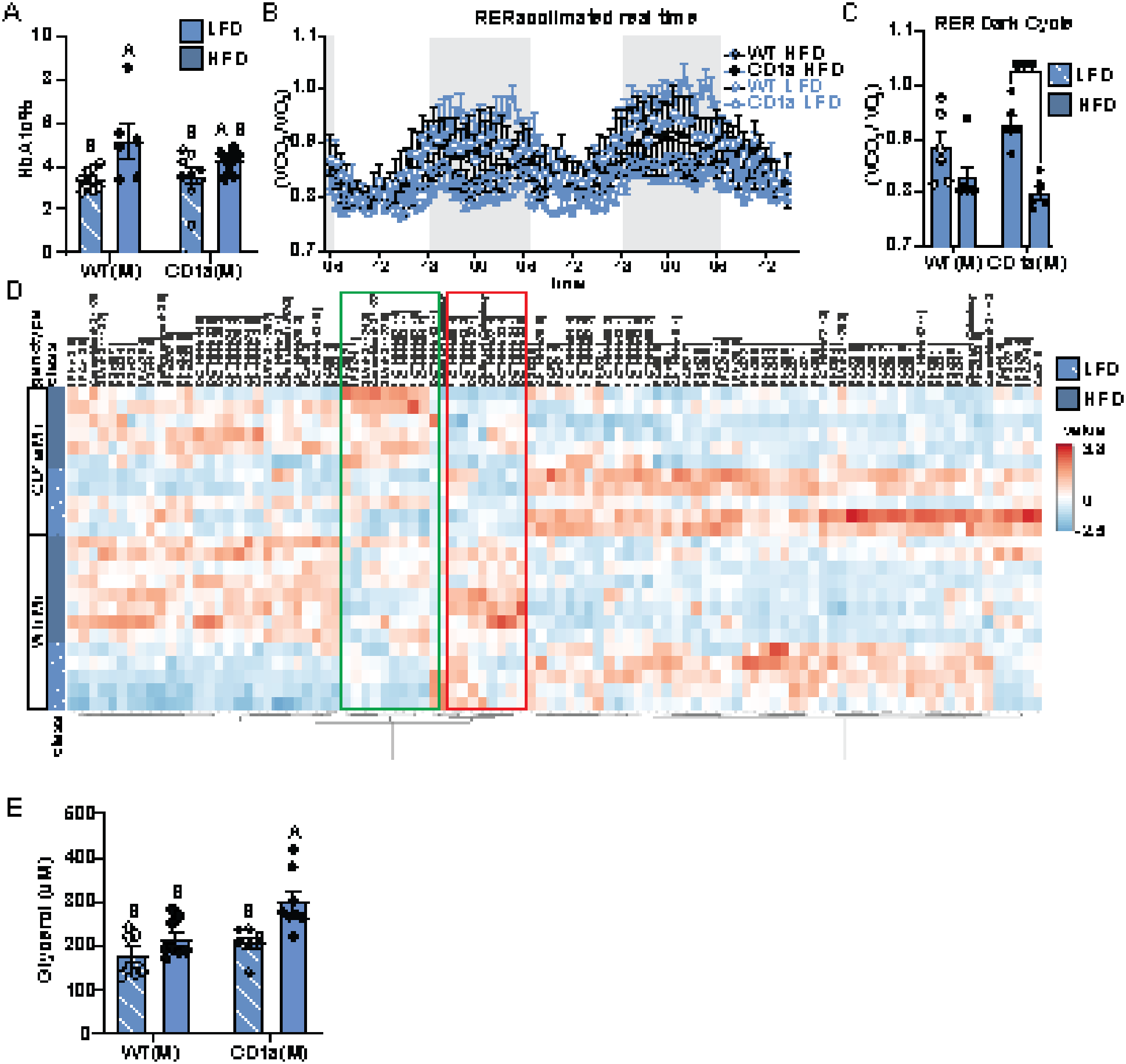
Male CD1a mice display altered metabolic preference and liver lipidomic profiles. **(A)** Week 16 HbA1c percent from fasted male mice whole blood 16 weeks after diet (Mean ± SEM). Statistical significance determined by two-way ANOVA with post-hoc Tukey. Bars with different letters denotes significant difference (p<0.05). **(B)** Metabolic Chamber VCO2/VO2 ratio from individually caged male mice at 22 weeks on diet (Mean ± SD). **(C)** Average VCO2/VO2 ratio of the during second dark cycle (Mean ± SD). Statistical significance determined by Two-way ANOVA with post-hoc Tukey (***p<0.001). **(D)** Heatmap of hepatic lipid species (z-scored values) clustered by genotype (WT vs. CD1a) and diet (LFD vs. HFD) in male mice; green and red boxes highlight lipid clusters of interest. **(E)** Volcano plots of hepatic lipid species altered in CD1a vs. WT mice on HFD, with significantly up- (12) and down-regulated (10) lipids annotated; color indicates log2 fold-change. **(F)** Total Ion Count of diacylglycerides <40 carbons in hepatic male livers at week 16.

We next measured fasting insulin at an early point (week 6) in male and female mice, and an intermediate time point (week 20) for male mice only, given the male specific phenotype **(Supp Fig. 4B and D**, **Fig. 2A)**. As expected, WT mice develop elevated fasting insulin levels, while CD1a male fasting insulin remained unchanged on HFD relative to LFD. Similar trends occurred in C-peptide 2 levels suggesting that lower insulin levels are likely due to a difference in secretion and not due to changes in insulin clearance. Given the comparable fasting glucose between WT HFD and CD1a HFD, we calculated HOMA-IR scores to determine differences in insulin resistance. WT HFD develop higher HOMA-IR scores than LFD, but CD1a HFD mice do not (**Figure 2B)**. In contrast, neither female WT nor CD1a HFD mice show an increase in insulin or C-peptide 2 compared to respective LFD controls. HOMA-IR also did not differ between female WT and CD1a mice irrespective of diet **(Figure 2C).** Finally, we measured fasting insulin in male mice at week 20 to determine if the CD1a insulin phenotype persisted beyond the 16 week end-point (**Supp Fig. 4B**). CD1a mice did not develop elevated insulin levels or higher HOMA-IR by week 20 on a HFD **(Figure 2D)**. Together, these data suggest CD1a has sex-specific influence on insulin resistance. Male CD1a mice are protected from HFD-induced hyperinsulinemia and insulin resistance, whereas female mice become sensitized to HFD-induced hyperglycemia and lean mass loss.

### Female CD1a Tg mice response to a high fat diet produces a PMOS-like phenotype

The negative impact of HFD and poor metabolism on female reproductive function is well documented^39–41^. Given the pronounced sex differences observed in CD1a mice and the development of metabolic dysfunction in females, we next investigated the impact of CD1a and HFD on the reproductive physiology of female mice. At baseline, serum luteinizing hormone (LH) and follicle stimulating hormone (FSH) levels were comparable between female WT and CD1a mice (**Supp Fig. 5A**). Growth hormone (GH), and prolactin (PRL) levels were also comparable between genotypes at baseline and by week 24 (**Supp Fig. 5B–C**). By week 24, female CD1a HFD mice developed a 2-fold increase in serum LH concentration, whereas WT did not **(Fig. 3A**). There was no difference in FSH concentration **(Fig. 3B)**. Given the elevated LH, we determined if there were changes in androgen levels. After 24 weeks on HFD, plasma testosterone levels were significantly elevated in WT HFD relative to WT LFD mice (**Fig. 3D**). Both CD1a groups developed significantly higher serum testosterone concentration than corresponding WT controls with CD1a HFD females having the highest testosterone levels (**Fig. 3D**). Because elevated LH disrupts estrus cycles, we next assessed estrus cyclicity. By 16 weeks into the diet, female CD1a mice showed reduced time spend in estrous irrespective of the percent fat in the diet (**Supp Fig. 5D–E**). When maintained on standard chow diet, both CD1a and WT mice demonstrated normal, uninterrupted estrous cycling, indicating that the LFD disruption might due to the lipid composition of the diet and is exacerbated by a HFD, especially in CD1a female mice (**Supp. Fig. 5F**). Reduction in cyclicity and time spent in the estrus stage persisted in CD1a mice into week 30 of diet. Female CD1a HFD mice were largely arrested in diestrus (**Fig. 3D-E**). Histological analysis of ovarian morphology revealed no significant difference in number of corpora lutea (**Fig. 3F-G**). However, female CD1a mice developed higher numbers of cystic follicles relative to their LFD control (**Fig. 3H**). Taken together, these data implicate an interaction between CD1a and HFD that produces symptoms observed in polyendocrine metabolic ovarian syndrome (PMOS, formerly known as PCOS).

**Figure 5.**
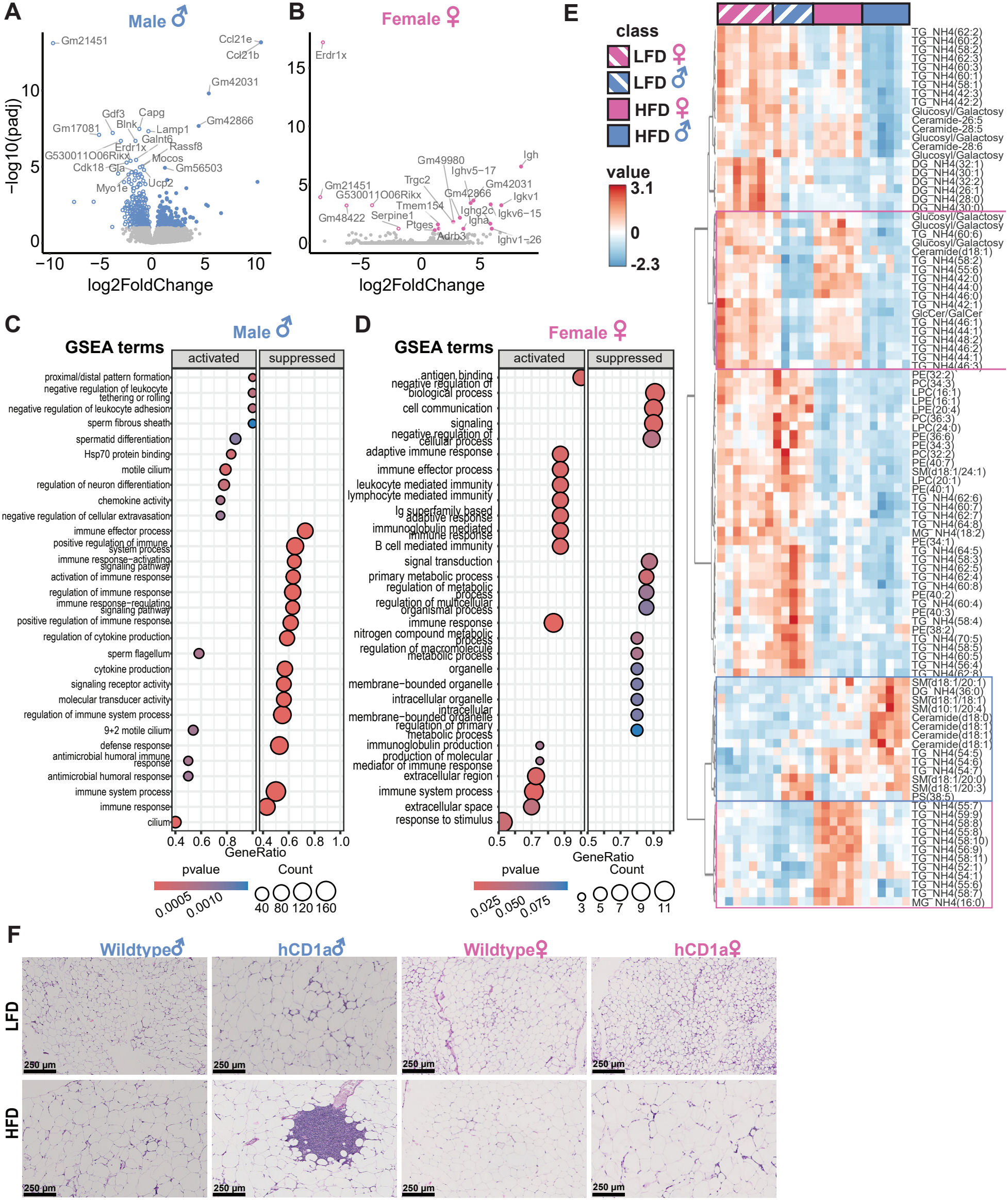
Sexually dimorphic immune responses to HFD accompany distinct lipid profiles in CD1a mice (A-B) Volcano plots of differentially expressed genes in adipose tissue from male **(A)** and female **(B)** mice after 16 weeks on diet, comparing CD1a HFD with WT HFD. Colored points indicate significantly altered genes. **(C-D)** Dot plots of gene ontology terms associated with increased or decreased expression in male **(C)** and female **(D)** adipose for the CD1a HFD versus WT HFD comparison. **(E)** Heatmap of adipose lipid species in male and female CD1a mice fed LFD or HFD after 15 weeks on diet. Values are z-scored **(F)** Representative H&E-stained adipose sections from male and female WT and CD1a mice after 35 weeks on diet. Data are presented as mean ± SEM. Groups that do not share a letter differ significantly (p < 0.05; two-way ANOVA followed by Tukey’s multiple-comparisons test).

### Male CD1a Tg response to a high fat diet improves whole body lipid metabolism

CD1a conferring resistance to hyperinsulinemia and insulin resistance in male mice was unexpected. Thus, we measure HbA1c percentage due to its stability and reflection of the 2-3 week glucose level average. Unlike fasting blood glucose, CD1a mice did not develop higher HbA1c percentage compared to CD1a LFD whereas WT HFD mice did **(Fig. 4A)**.Thus, we further aimed to understand the metabolic pathways that might mediate protection from HFD-induce insulin resistance. To this end, we performed bulk transcriptomics on liver, adipose, and muscle after 16 weeks on diet and quantified the number of up- and down-regulated genes by sex and tissue. Male mice showed the most transcriptomic reprogramming in liver tissue with adipose also displaying substantial changes **(Supp Fig. 6A)**. The most significant differentially expressed protein coding gene in liver between HFD CD1a and HFD WT was Sco2, important for mitochondrial electron transport chain (**Supp Item 1**). Further, fatty acid transport and beta-oxidation pathways were amongst the top outputs for GSEA enrichment comparing CD1a HFD male mice to WT HFD male mice (**Supp Item 1**). Therefore, we tested whole body metabolism in male mice using metabolic chambers at 24 weeks of diet.

**Figure 6.**
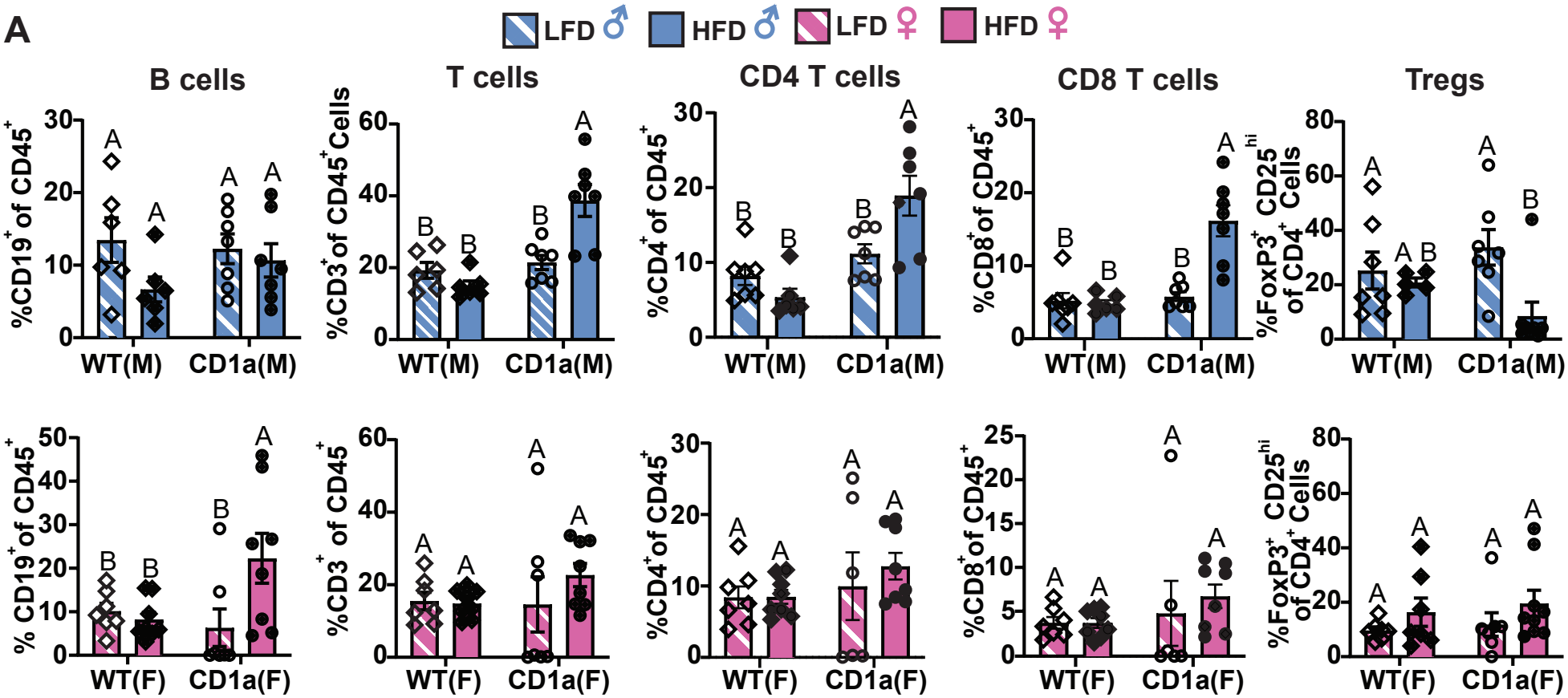
HFD-fed CD1a mice exhibit male T cell enrichment and female B cell enrichment in adipose tissue. **(A)** Flow cytometry quantification of adipose lymphocytes after 35 weeks on diet in males (upper row) and females (lower row). From left to right: B cells (CD19⁺), T cells (CD3⁺), CD4⁺ T cells, and CD8⁺ T cells, each expressed as a percentage of CD45⁺ cells; and regulatory T cells (FoxP3⁺CD25^hi^), expressed as a percentage of CD4⁺ cells. Data are mean ± SEM. Statistical significance was assessed by two-way ANOVA followed by Tukey’s multiple-comparisons test. Groups that do not share a letter differ significantly (p < 0.05).

CD1a mice had a significant difference in VCO_2_/VO_2_ between LFD and HFD suggesting a bigger shift from glucose to lipid utilization during their active dark phase under a HFD **(Fig. 4B-C).** Interestingly, CD1a LFD mice had the highest VCO_2_/VO_2_ ratio and CD1a HFD has the lowest VCO_2_/VO_2_ ratio making CD1a LFD the most glycolytic and CD1a HFD the most lipid oxidative of the group **(Fig. 4B-C).** These differences were not due to changes in locomotor activity or heat production **(Supp Fig. 6B-C)**. Overall individual mouse food consumption did differ between groups, but varied during dark phase **(Supp Fig. 4R, Supp Fig. 6D-F)**.

To determine whether these shifts in metabolic activity coincided with changes in liver lipid metabolism, we performed lipidomics on liver samples using LC-MS. Hepatic lipidomics revealed genotype-associated differences in lipid composition under both LFD and HFD conditions. A cluster containing TG species with high summed carbon numbers and multiple double bonds was relatively enriched in HFD-fed CD1a males, whereas a separate cluster containing several DG species showed lower relative abundance than in WT HFD mice **(Fig. 4D)**. We identified 15 increased and 3 decreased lipid species in CD1a versus WT mice on LFD, and 12 increased and 10 decreased species on HFD **(Supp. Fig. 6G–H)**. Under HFD, increased species included highly unsaturated TGs such as TG(62:12), TG(62:13), and TG(60:8), together with PE(40:6) and lysophosphatidylserine LPS(24:1), whereas DG(32:1) was decreased (**Supp. Fig. 6H)**. To determine whether the observed shift in lipid composition was associated with altered lipolysis, we measured circulating glycerol. CD1a HFD male mice had significantly increased circulating glycerol (**Fig. 4E**). Together, these data demonstrate remodeling of hepatic neutral lipids and phospholipids, including increased abundance of selected highly unsaturated TGs in CD1a HFD mice and elevated lipolysis that may influence the hepatic lipid pool.

### Divergent adipose inflammatory phenotypes correspond with sexually dimorphic metabolic responses to HFD

After establishing the sexually dimorphic metabolic response of CD1a mice to a HFD, we asked whether these divergent metabolic responses were accompanied by sex-dependent changes in adipose inflammation, a lipid-rich environment that is a plausible site for CD1a-mediated lipid antigen presentation and consequent immune activation. To investigate the possibility that adipose inflammation might contribute to the metabolic effects of CD1a, we probed the bulk adipose transcriptomic data (**Supp Fig. 6A**). Male CD1a mice upregulated T cell chemoattract chemokines *Ccl21b* and *Cccl21e* and down regulated several myeloid inflammatory genes *(Lamp1, Capg, Gdf3)* **(Fig. 5A).** In female CD1a HFD mice, adipose had several upregulated immunoglobulin genes (*Igh*, *Igha*, *Igh2c*, *Ighv5-17*, *IgKv1, Igkv6-15,* and *Ighv1-26*) **(Fig. 5B)**. We next performed Gene Set Enrichment Analysis (GSEA) to broadly understand the change in biological processes. Despite upregulation of chemoattractant genes and leukocyte motility pathways, immune effector and cytokine function pathways were suppressed in CD1a HFD male mice **(Fig. 5C).** CD1a female adipose upregulated B cell and immunoglobulin pathways as well as overall lymphocyte response, while suppressed pathways were predominantly metabolic process regulation **(Fig. 5D)**.

To determine if these transcriptomic changes in immune signatures coincided with probable CD1a antigens in the microenvironment, we performed lipidomics on male and female CD1a mice. CD1a male mice had several elevated sphingomyelin and ceramides species as well as polyunsaturated very long chain triglycerides compared to females. Female CD1a HFD also maintained a different pool of polyunsaturated very long chain triglycerides compared to male CD1a HFD **(Fig. 5E).** Overall, transcriptomic data suggest increased inflammatory response in both male and female CD1a mice in HFD but with distinct sex-specific manifestation including suppression of effector function in males with concurrent changes in lipid species.

Given the increased immune cell transcriptomic signatures of CD1a mice on HFD compared to WT, we analyzed adipose tissues for immune infiltrates. Gonadal WAT from both male and female CD1a mice had dense immune infiltrates **(Fig. 5F-G).** We therefore phenotyped the composition of the CD1a-driven immune cell infiltrates (**Supp Fig. 7A).** As previously published, WT mice showed an increase in the proportion of CD11b+ MHCII+ F4/80+ macrophages when on HFD relative to LFD ^42^. CD1a mice did not. Other myeloid cells did not show changes across WT or CD1a groups **(Supp Fig. 7B).** Female CD1a LFD mice had significantly higher proportion of CD11b+ CD11c+ F4/80- MHCII- monocytes than both WT LFD and CD1a HFD **(Supp Fig. 7C).** Overall, the immune infiltrates in male CD1a mice on a HFD consisted of increased CD4+ and CD8+ T cells, while a significant reduction in FoxP3+ cells was observed (**Fig. 6A**). Specifically, CD8+ T cells were significantly higher in CD1a HFD compared to CD1a LFD mice, but CD4+ T cells were only significantly higher in CD1a HFD relative to WT HFD mice. Unlike male CD1a mice, female CD1a HFD mice immune infiltrates were characterized by CD19+ B cells with no differences in T cells, consistent with the transcriptomic signature of increased immunoglobulin genes (**Fig. 6A**). These suggests a sex-specific regulation of CD1a-mediated responses that correlate with sex-specific metabolic protective or sensitizing phenotypes and development of reproductive disruption in female mice.

## Discussion

Our findings identify sex-dependent effects of human CD1a expression on metabolic adaptation and adipose immune composition during high-fat feeding. Despite comparable diet-induced weight gain, male CD1a mice exhibited reduced hyperinsulinemia compared to WT, whereas female CD1a mice developed greater glucose intolerance accompanied by impaired reproductive function. These divergent physiological outcomes were associated with distinct adipose immune responses to diet, with males characterized by T cells and females by B cells. Puzzlingly, increased adipose T cell accumulation in males coincided with reduced immune activation, effector, and cytokine transcriptional programs, indicating that lymphocyte accumulation does not necessarily reflect a more inflammatory tissue environment. Together, these findings establish CD1a expression as a determinant of sex-dependent responses to dietary excess and raise the possibility that differences in lipid-associated immune responses contribute to metabolic protection or susceptibility.

The male CD1a phenotype suggests that the metabolic consequences of high-fat feeding depend on factors beyond the extent of adiposity. Uncoupling of metabolic dysregulation such as insulin resistance and glucose control from weight gain have been described in mouse models^43^ and in humans (metabolically healthy obesity)^44,45^. In our study, reduced hyperinsulinemia and lower estimated insulin resistance despite comparable weight gain were accompanied by changes in lipid composition and adipose immune programs, raising the possibility that altered lipid handling and immune responses contribute to metabolic protection. Consistent with altered substrate utilization, male CD1a mice exhibited a lower respiratory exchange ratio during the active phase on HFD than on LFD, without corresponding differences in measured heat production, locomotor activity, or overall food intake. Together, these observations suggest that adaptation to dietary lipid availability, rather than reduced weight gain, may contribute to the favorable metabolic phenotype.

In contrast to the T cell enrichment observed in males, female CD1a mice exhibited increased adipose B cell accumulation accompanied by enrichment of immunoglobulin and immune effector transcriptional programs. Previous studies have demonstrated that B cells can promote obesity-associated metabolic dysfunction through modulation of T cell responses and production of pathogenic IgG antibodies^18,19^. Our findings raise the possibility that a B cell response has a direct role in glucose regulation. However, whether these cells contribute directly to the metabolic phenotype, and whether their accumulation depends on CD1a-reactive T cell help, remain unresolved.

The female CD1a phenotype also extended beyond glucose dysregulation to reproductive disruption. Dietary fat exposure has been shown to impair estrous cyclicity and alter ovarian function, including in mice that do not develop obesity^46,47^. HFD can also alter LH pulsatility in an estrous-stage-dependent manner^48^, highlighting the sensitivity of reproductive regulation to dietary intake. There is precedent in humans that greater adherence to Western and high-glycemic-index or high-fat dietary patterns are associated with increased odds of polyendocrine metabolic ovarian (PMOS)^49^. However, HFD alone does not induce PMOS-like phenotypes in female WT mice. We observed elevated LH and testosterone, disrupted estrous cycling, and increased cystic follicles in HFD-fed CD1a females, which together reproduce key phenotypes of PMOS^50^. Importantly, elevated testosterone and cycling abnormalities were also evident in CD1a females on LFD, suggesting that aspects of reproductive susceptibility are not restricted to high fat feeding but the interaction of CD1a expression and dietary lipid composition. Therefore, CD1a is a molecule of interest in the pathophysiology PMOS-associated inflammation. Together, these findings provide a model for investigating how CD1a-associated immune responses intersect with dietary and endocrine regulation of female metabolic and reproductive health.

Sex-dependent differences in the tissue lipid environment provide one potential explanation for the divergent immune and metabolic phenotypes of male and female CD1a mice. Both obesity and sex influence systemic and tissue lipid composition^1,51^, potentially altering the endogenous ligands available for CD1a presentation. Some lipid species differed between sexes on LFD without evidence of a sex-dependent response to HFD, whereas others were comparable on LFD but became sexually divergent on HFD. These patterns suggest that both pre-existing sex differences and responses to dietary fat may shape the lipid environment available for CD1a presentation. Consistent with this possibility, male and female CD1a mice exhibited distinct adipose lipid profiles. Male CD1a displayed elevated ceramides. Ceramides have been described as contributors to insulin resistance and candidates for CD1a lipid antigens^52–55^.

Female adipose contained higher levels of several unsaturated TG species and lower DAG abundance, whereas males exhibited enrichment of longer, more highly polyunsaturated TG species, ceramides, and sphingomyelins. These differences identify distinct lipid environments in which CD1a-associated immune responses develop, although they do not establish which lipids are presented or whether lipid remodeling precedes the immune changes.

The functional consequences of these lipid differences may depend on their effects on CD1a–TCR recognition. CD1a can support both recognition of specific lipid antigens and autoreactive recognition in which bound lipids regulate TCR access to the CD1a surface^21,22,55^. CD1a has been reported to generally bind 38-40 carbon length lipids and preferentially bind 42 carbon sphingomyelins (SM), diacylglycerols (DAGs), and 34-42 carbon ceramides(Cer)^55^. Previous work has shown SMs as negative regulators of CD1a-TCR engagement by sterically hindering binding^22^. Additionally, the existence of ‘headless’ or small lipids that do not protrude from the cleft prompting direct CD1a-TCR interaction might suggest that in some cases, lipids antigens are unnecessary and CD1a access is the primary requirement^52,56^. However, others have shown that CD1a presentation of urushiol, a 15-carbon lipid responsible for poison ivy skin irritation, generate memory and respond in an urushiol-dependent manner, empty CD1a did not induce reactivation^21^. Together, the current body of work points to a competitive yet antigen specific model where certain self-lipids sterically hinder CD1a binding until displaced by lipid insult inducing lipid-antigen specific T cell response. Thus, the balance of stimulatory, permissive, and inhibitory ligands may be more informative than the abundance of any single lipid class alone. The enrichment of sphingomyelins in male adipose is particularly relevant to the coexistence of increased T cell accumulation and suppressed immune effector transcriptional programs, raising the possibility that local lipid composition modulates the response to CD1a. This creates a scenario in which CD1a-restricted T cells surveil for changes in the lipidome and their role in lipid rich tissues where they are crucial to homeostasis and pathogenesis such as in adipose. However, whole-tissue lipidomics cannot identify the CD1a-bound repertoire or predict its net immunological activity. Determining whether male and female adipose lipids differentially support CD1a-dependent T-cell responses will be necessary to test this explanation.

This study demonstrates that human CD1a expression modifies the immune and metabolic responses to high-fat feeding. Anti-lipid T cell inflammation can both protect from or sensitize to HFD. These divergent outcomes highlight the importance of biological context in determining the consequences of lipid-associated adaptive immune responses. By incorporating a lipid antigen-presenting molecule absent from conventional mouse strains, CD1a mice provide a platform for defining how dietary lipids engage adaptive immunity and how these responses influence metabolic and reproductive physiology. This work sets the foundation for using this model to investigate lipid ligands, responding lymphocytes, and tissue interactions that determine whether adaptive immune responses to dietary excess support metabolic adaptation or contribute to dysfunction.

## Supporting information

Supp Item

## Acknowledgements

We thank the Winau laboratory at Harvard for generously sharing the human CD1a transgenic mice and providing valuable guidance on their use and experimental characterization.

## Data and materials availability

Data supporting the findings of this study are included in the manuscript and supplementary materials. Raw and processed transcriptomic data will be deposited in GEO, and lipidomics data will be deposited in Dryad. Additional data and analysis code are available from the corresponding author upon reasonable request. Requests for human CD1a transgenic mice should be directed to the corresponding author and are subject to applicable material transfer agreements and permissions from the originating laboratory.

## Author Contributions

Conceptualization: JAA, DN

Methodology: JAA, KW, MLL, CJ, DN

Investigation: JAA, KW, MLL, CN, ZD, NU, CG, GD, RP, SM, HC, RH, JR, JA, CJ, AR, SA, NN, JK

Visualization: JAA, KW, MLL, CN

Supervision: AM, CJ, MS, DN

Writing—original draft: JAA, KW

Writing—review & editing: all authors

