## Supplementary material for "CD1a mediated Immune Responses to High Fat Diet Produces Sexually Divergent Metabolic Phenotypes": Supp Fig

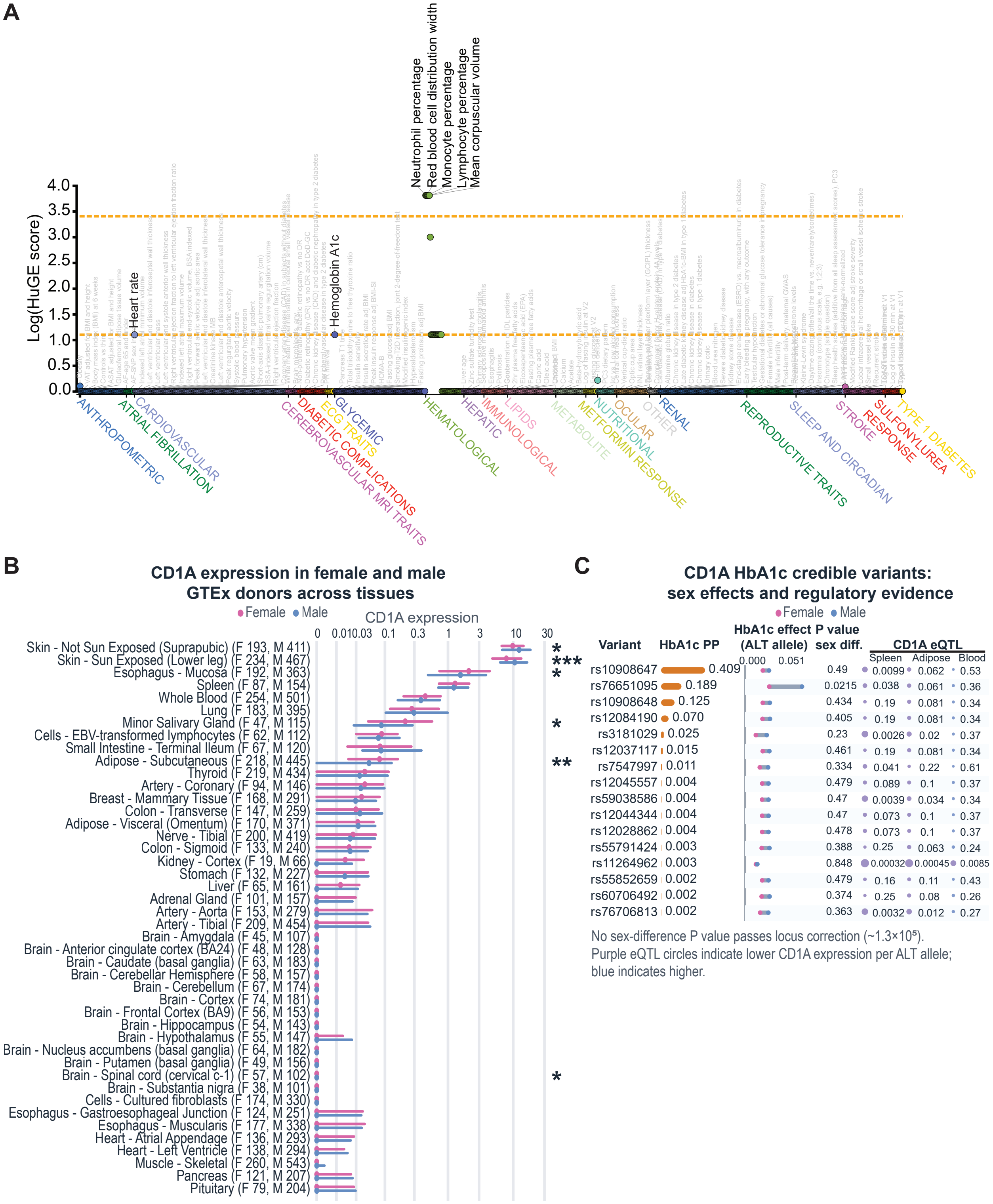


| Variant | HbA1c PP | HbA1c effect (ALT allele) | P value sex diff. | CD1A eQTL | | |
|---|---|---|---|---|---|---|
| | | 0.000 0.051 | | Spleen | Adipose | Blood |
| rs10908647 | 0.409 | | 0.49 | 0.0099 | 0.062 | 0.53 |
| rs76651095 | 0.189 | | 0.0215 | 0.038 | 0.061 | 0.36 |
| rs10908648 | 0.125 | | 0.434 | 0.19 | 0.081 | 0.34 |
| rs12084190 | 0.070 | | 0.405 | 0.19 | 0.081 | 0.34 |
| rs3181029 | 0.025 | | 0.23 | 0.0026 | 0.02 | 0.37 |
| rs12037117 | 0.015 | | 0.461 | 0.19 | 0.081 | 0.34 |
| rs7547997 | 0.011 | | 0.334 | 0.041 | 0.22 | 0.61 |
| rs12045557 | 0.004 | | 0.479 | 0.089 | 0.1 | 0.37 |
| rs59038586 | 0.004 | | 0.47 | 0.0039 | 0.034 | 0.34 |
| rs12044344 | 0.004 | | 0.47 | 0.073 | 0.1 | 0.37 |
| rs12028862 | 0.004 | | 0.478 | 0.073 | 0.1 | 0.37 |
| rs55791424 | 0.003 | | 0.388 | 0.25 | 0.063 | 0.24 |
| rs11264962 | 0.003 | | 0.848 | 0.00032 | 0.00045 | 0.0085 |
| rs55852659 | 0.002 | | 0.479 | 0.16 | 0.11 | 0.43 |
| rs60706492 | 0.002 | | 0.374 | 0.25 | 0.08 | 0.26 |
| rs76706813 | 0.002 | | 0.363 | 0.0032 | 0.012 | 0.27 |

No sex-difference P value passes locus correction ($\sim 1.3 \times 10^{5}$). Purple eQTL circles indicate lower CD1A expression per ALT allele; blue indicates higher.

**Supplementary Figure 1. Human CD1a gene linked to Blood Glucose Regulation and Sex (A)** AMP Common Metabolic Disease Dataset Human Genetic Evidence (HuGE) Scores for CD1a across various phenotypes and tissue samples. Lower dashed boundary signifies score of 3 (Moderate) and upper dashed boundary signifies score of 350 (Extreme). **(B)** GTEx data set of CD1a expression across various tissues in male (Blue) and female(Pink) samples identify basal CD1a expression (TPM, median with interquartile range) and differences in expression between sexes in skin, adipose, and salivary glands (*$P<0.05$. **$P<0.01$. ***$P<0.001$,uncorrected). **(C)** Integration of UK Biobanks effects, GTEx, CD1a eQTLS, and ENCODE to assess CD1a variant relation to HbA1c via posterior probability (PP) of causality (female vs. male, ALT allele), P-value for sex difference, and CD1A eQTL effect magnitude (purple = lower CD1A expression per ALT allele, blue = higher). No sex-difference P-value passed locus-wide correction (threshold $\sim 1.3 \times 10^{-4}$).

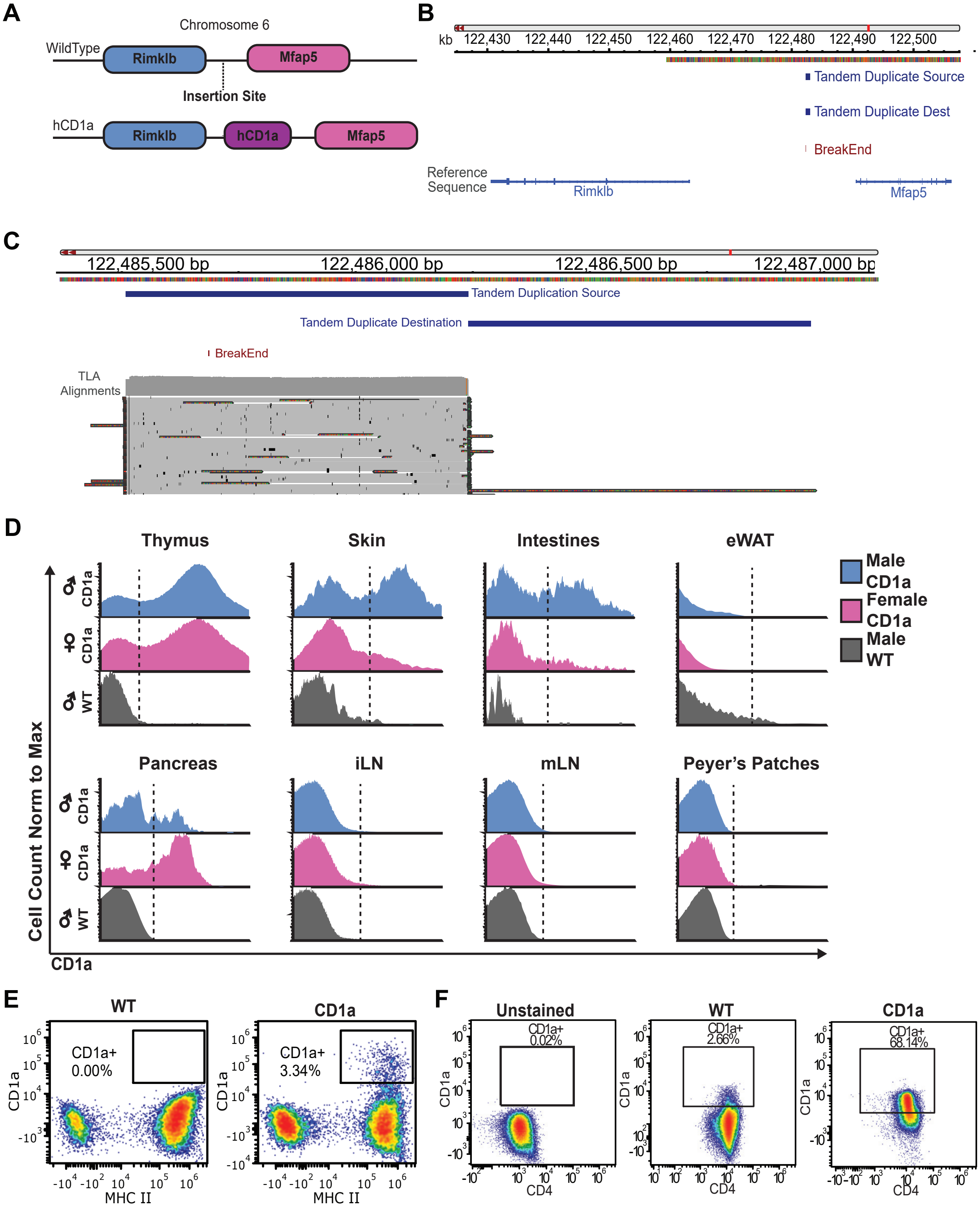


**Supplementary Figure 2. hCD1a transgenic mice insertion site and expression validation.** **(A)** Schematic of insertion site of hCD1a gene between Rimklb-Mfap5 locus on chromosome 6. **(B)** IGV visualization Structural Variant (SV) mapping location denoting insertion site at kbp scale. **(C)** IGV visualization with SVs and aligned CD1a Target Locus Amplification (TLA) reads at bp scale. **(D)** CD1a expression across various tissues CD1a male (Blue), CD1a female (Pink) and WT male (Black) on regular chow recapitulate reported expression in human tissues (intestines, skin, thymus). **(E)** Representative flow plot of CD1a expression in mouse adipose DCs (CD45+ CD11c+). (F) CD1a expression of CD4+ thymocytes in CD1a mouse thymus.

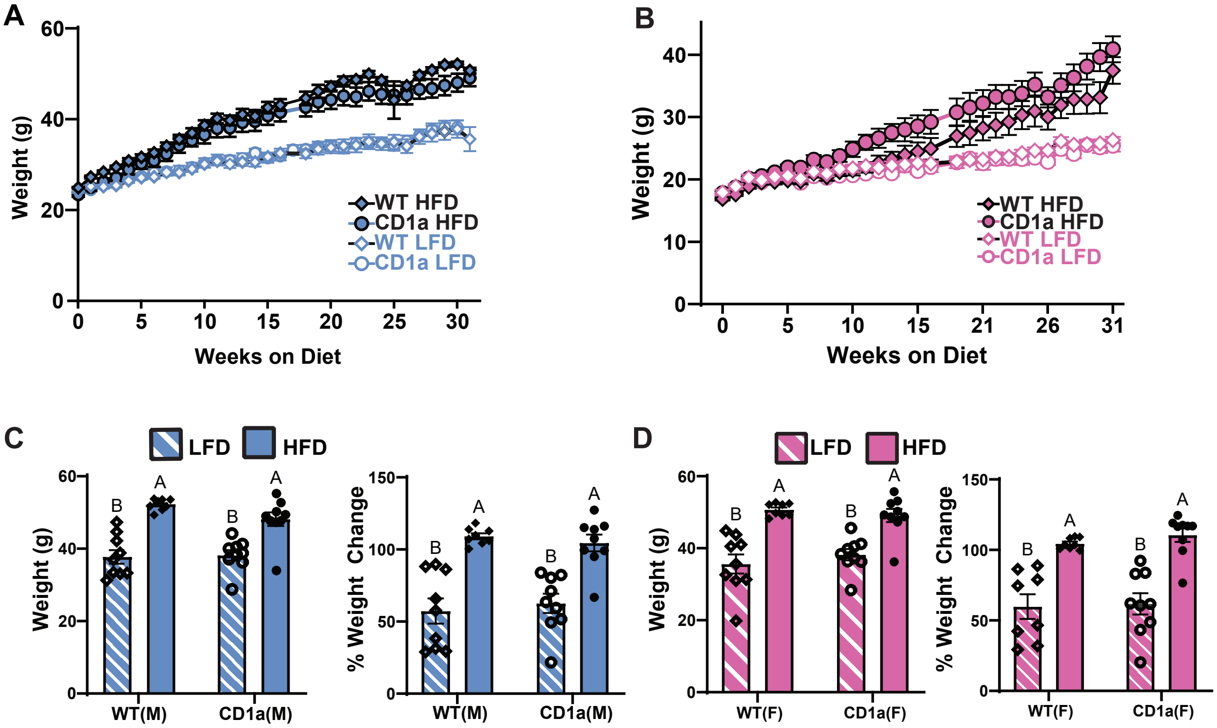


**Supplementary Figure 3. CD1a mice have comparable weight gain on HFD.**
**(A)** CD1a mice gain weight (g, Mean ± SEM) comparably to WT controls on HFD. **(B)** Long term (31 weeks) weight and percent weight change (Mean ± SEM) comparable between WT and CD1a mice of both sexes. **(C)** Insulin Tolerance Test (ITT) of male CD1a mice resulted in hypoglycemic shock in CD1a LFD mice. Different letters denote significant differences ($p<0.05$, two-way ANOVA with post-hoc Tukey)

•

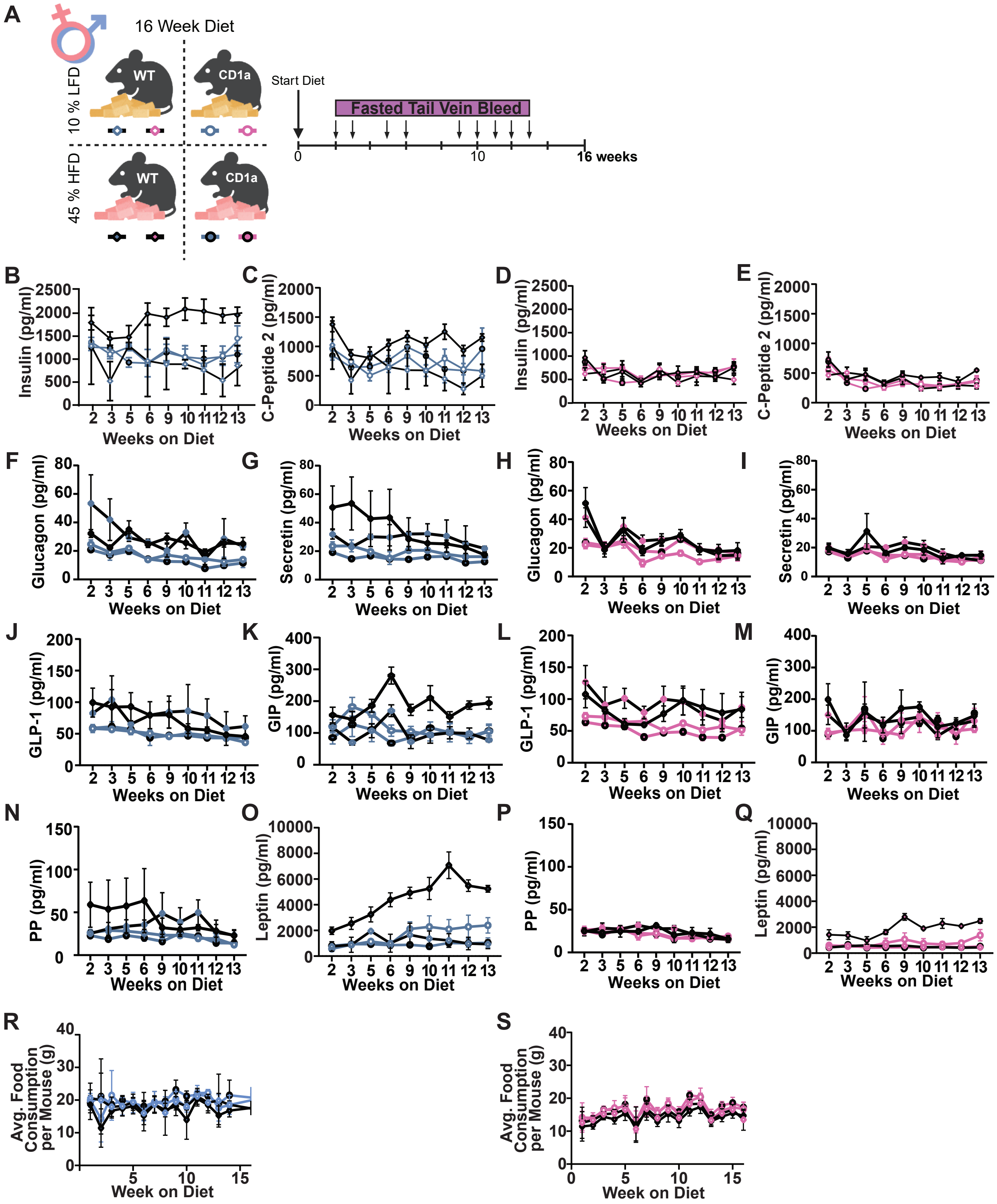


**Supplementary Figure 4. Circulating metabolic hormones on HFD challenge.**
**(A)** Schematic of pilot longitudinal fasting plasma sampling of intermediate length diet (16 week diet, male n=2-8, female n=4-7) used for Luminex hormone level quantification. **(B-C)** Male (blue) and female (pink) fasting insulin levels (pg/ml) and C-Peptide 2 (pg/ml). (Mean ±SEM). **(D-E)** Male (blue) and Female (pink) Glucagon, Secretin, GLP-1, GIP, and Pancreatic Polypeptide (pg/ml, Mean ± SEM). **(F-G)** Male (blue) and female (pink) Leptin (pg/ml, Mean ±SEM) and Average food consumption per mouse per week (g, Mean ±SEM).

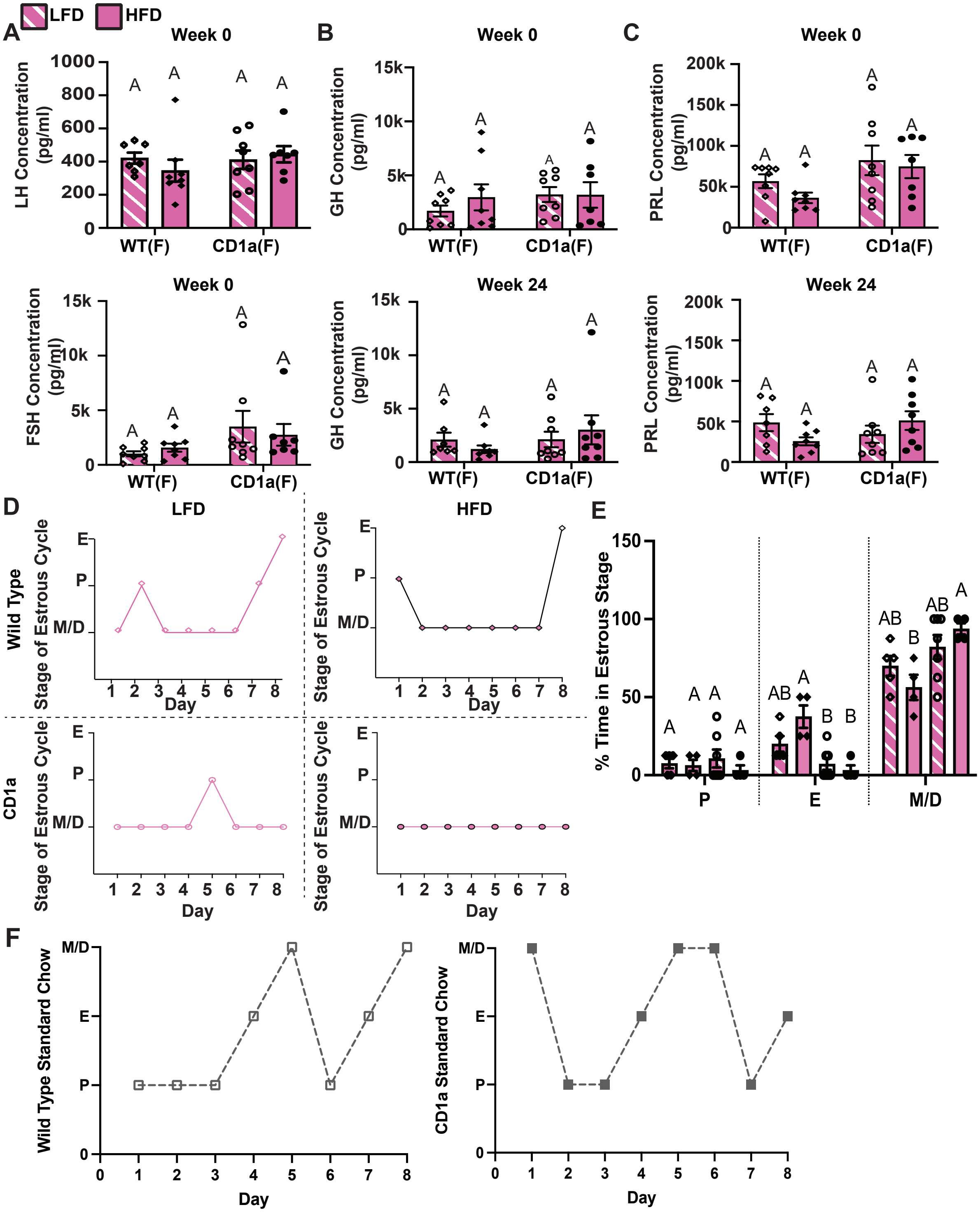


**Supplementary Figure 5. Baseline female CD1a hormone levels and development of disrupted estrous cyclicity. (A)** Serum LH (pg/ml) levels and fold change LH (Mean ± SEM) of mice prior to start of diets. Mice were cycled and retro-orbitally bled during diestrus stage **(B-C)** Serum levels of FSH (pg/ml), GH (pg/ml), and PRL (pg/ml) **(B)** before start of diet and **(C)** 24 weeks on diet (Mean ± SEM). **(D)** Representative estrous cycle stage transitions of mice 16 weeks on respective diets and **(E)** quantification of % time spent in each stage (Mean ± SEM). (F) Representative estrous cycle stage graphs of females 16 weeks on regular chow. Different letters denote significant differences ($p<0.05$, two-way ANOVA with post-hoc Tukey).

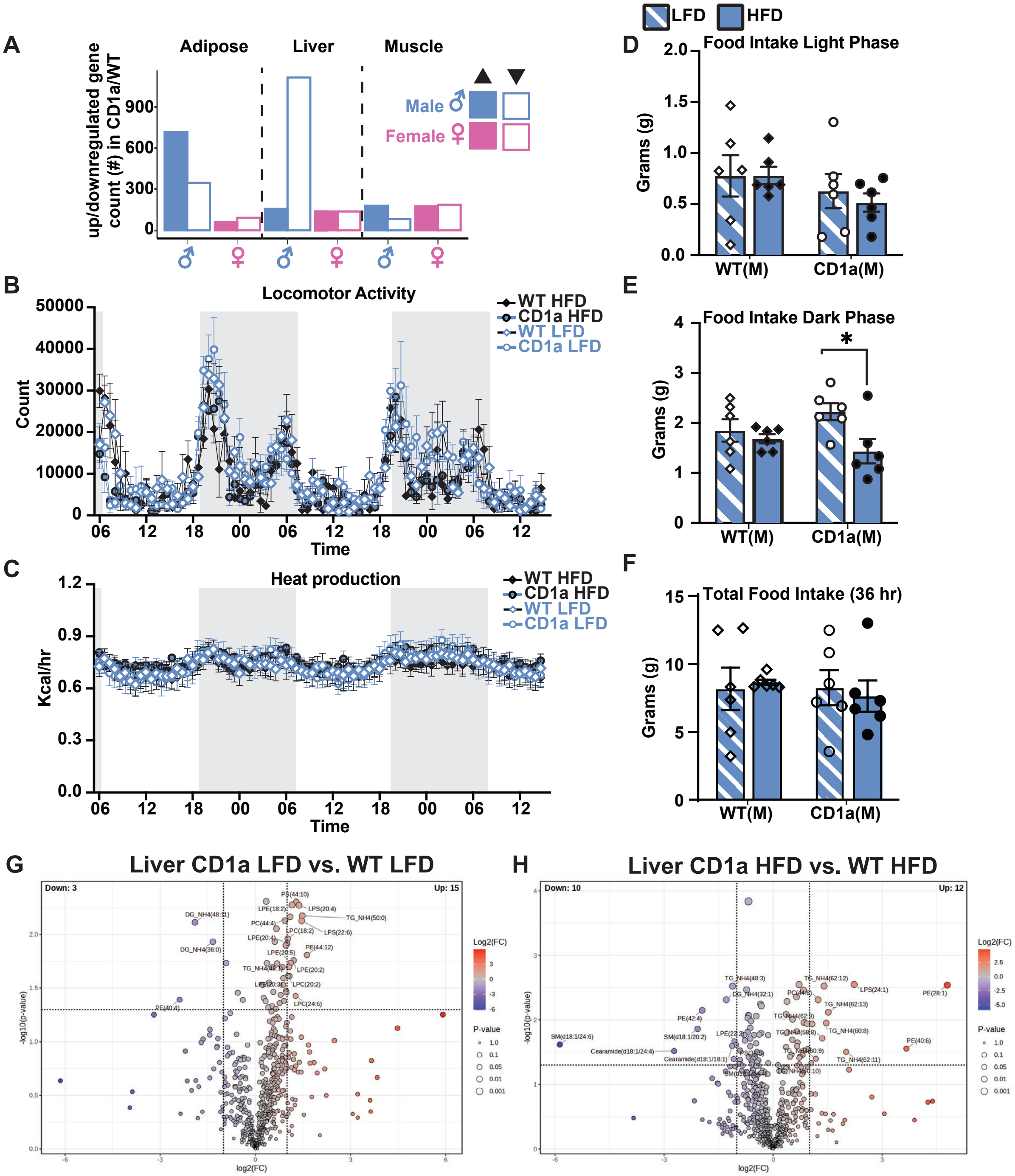


**Supplementary Figure 6. Male CD1a move, eat, and produce heat similarly to WT mice.**
**(A)** Quantification of bulk RNA sequencing showing upregulated(solid) and downregulated (translucent) genes in adipose, liver, and muscle of male (blue) and female (pink) mice after 16 weeks on diet. **(B-D)** Individually housed metabolic chamber data of male mice at Week 22 showing **(B)** locomotor activity (count), **(C)** Heat Production (kcal/hr), and **(D)** food consumption (g) during light and dark phases (Mean ± SD). Significance was determined by two-way T test ($*p<0.05$) **(E)** Total Ion counts of diacylglycerol species from lipidomic analysis from fasted male mouse livers 16 weeks on diet. (Mean ± SD).

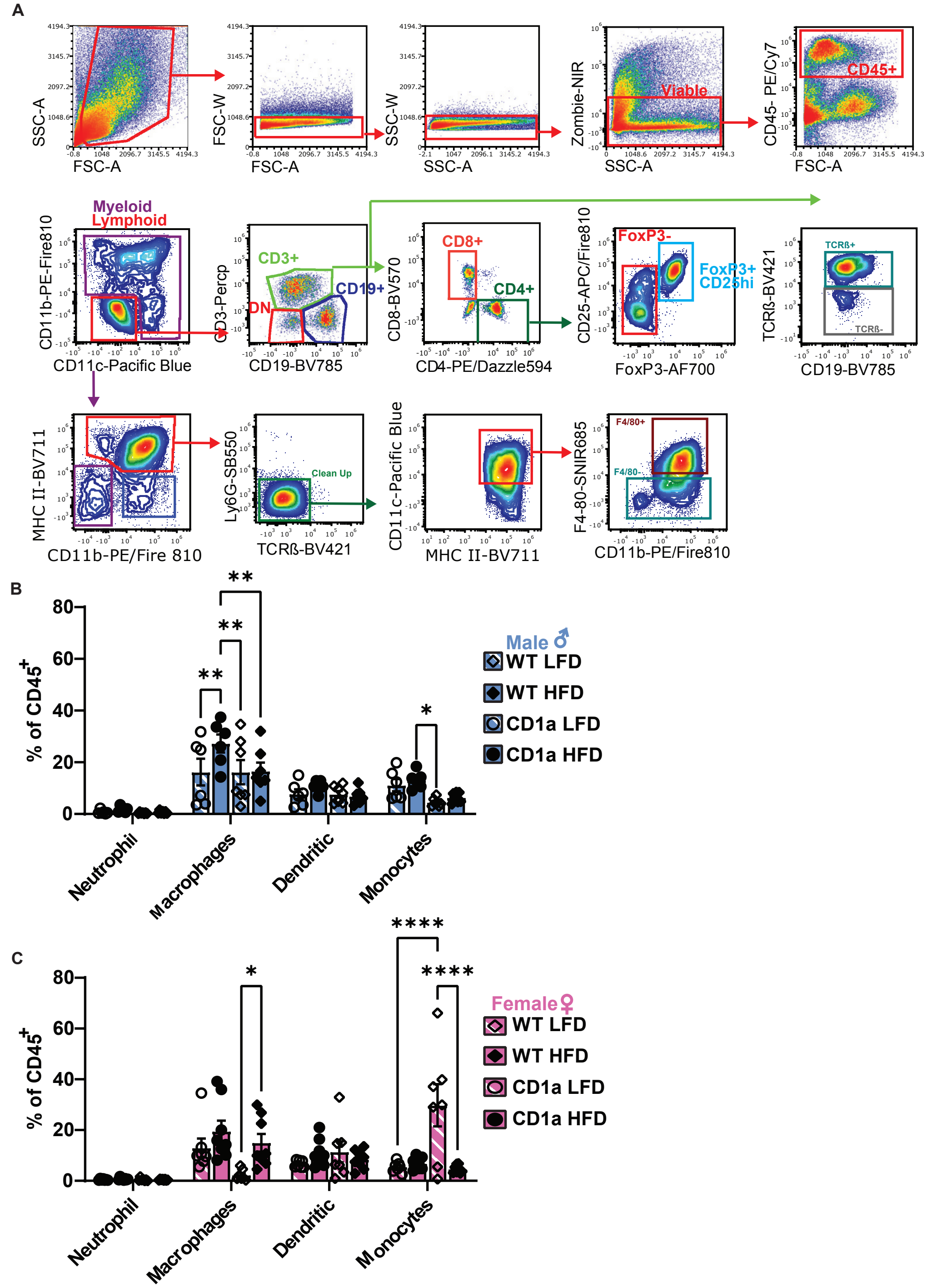


**Supplementary Figure 7. Spectral Flow Cytometry of Adipose tissue**

**(A)** Gating strategy used to analyze stromal vascular fraction of mouse adipose after 35 weeks on diet. **(B-C)** Quantification of Neutrophil (CD11b+ Ly6G+), macrophage (CD11b+, CD11c +, F4/80+), dendritic (CD11b+, CD11c+, MHCII+) and monocyte (CD11b+, MHCII-) cells as a percentage of CD45+ in adipose tissue of **(B)** male (blue) and **(C)** female (pink) mice after 35 weeks on diet. Statistical significance was determined by two-way ANOVA with post-hoc Tukey. (*$p<0.05$, **$p<0.01$, ****$p<0.0001$).
